# Predicting pre-surgical Electrocorticography from non-invasive Electroencephalography for surgical planning in drug-resistant epilepsy

**DOI:** 10.64898/2026.12.26.776861

**Authors:** Antonio Elias Sánchez-Soto, Eduardo Martínez-Montes

**Affiliations:** Department of Neuroinformatics, Cuban Neuroscience Center, Havana, Cuba

**Keywords:** ECoG, EEG, epilepsy, surgical planning, source localization, neuroimaging

## Abstract

Accurate pre-surgical planning in drug-resistant epilepsy requires precise localization of the epileptogenic focus and eloquent cortex. Electrocorticography (ECoG) remains the gold standard for cortical mapping, but its invasive nature restricts its use to intraoperative settings. Scalp electroencephalography (EEG) is non-invasive but lacks the spatial resolution required for neurosurgical guidance. We hypothesize that projecting the estimated primary current density from scalp EEG into a virtual whole-cortex ECoG space can recover topographic information highly similar to recorded ECoG, even if the cortex-level inverse solution is not perfectly exact. We developed a simulation-to-reality framework comparing eight regularized inverse estimators (four *L*_2_-norm: MN, wMN, LORETA, eLORETA; four sparse: Lasso and Elastic Net with *α* = 0.1, 0.5, 0.9) across two EEG montages (19 and 63 channels). We generated 600 simulations with Gaussian sources across the four major lobes under three signal-to-noise ratio conditions, evaluating peak localization and spatial extent in source and ECoG electrode space. Source space revealed a structural trade-off: *L*_2_-dominant methods maximized peak localization, while sparse penalties better preserved spatial extent. Crucially, projection to ECoG space inverted this focality pattern: *L*_2_ estimators produced topographically faithful reconstructions with adequate estimated extent, whereas sparse methods yielded excessively focal fields. Thus, simpler, computationally efficient methods can obtain excellent cortical mapping when evaluated in electrode space. Experimental validation with simultaneous EEG/ECoG recordings from a *Macaca fuscata* confirmed the approach’s viability for cortical topographic mapping, despite the amplitude underestimation characteristic of quadratic regularization. These findings provide a quantitative, clinically actionable guide for virtual ECoG reconstruction as a non-invasive tool for pre-surgical planning, particularly for identifying surgical entry points and guiding craniotomy design, without replacing intraoperative ECoG for exact delineation of resection margins.

## 1 Introduction

Epilepsy is a prevalent neurological disorder characterized by recurrent, unprovoked seizures, representing a major global health burden that significantly impacts patients’ quality of life and carries substantial socioeconomic costs (Thijs et al., 2019; World Health Organization, 2024). The cornerstone of clinical management is pharmacological therapy with anti-seizure medications (ASMs), which successfully achieve sustained seizure freedom in approximately two-thirds of patients. However, about 30% of individuals develop pharmacoresistant (or drug-resistant) epilepsy, defined by the International League Against Epilepsy (ILAE) as the failure of adequate trials of two tolerated, appropriately chosen, and used ASM schedules to achieve sustained seizure freedom (Kwan et al., 2010; Perucca, Loscher, and Vezzani, 2023). For this population, alternative interventions such as neuromodulation (e.g., Vagus Nerve Stimulation, Responsive Neurostimulation, and Deep Brain Stimulation) have emerged as potential therapeutic options. While these modalities offer palliative benefits and seizure reduction, they are generally less effective at achieving complete seizure freedom, carry inherent surgical and hardware-related risks, and often require lifelong device management (Morrell and Group, 2011; Fisher et al., 2010). Consequently, surgical resection of the epileptogenic zone remains the most common and effective option for carefully selected candidates, offering the highest probability of long-term seizure freedom and significant improvements in cognitive and psychosocial outcomes (Wiebe, Blume, et al., 2001; Helmstaedter and Witt, 2015).

The success of epilepsy surgery fundamentally depends on accurately localizing the epileptogenic focus and delineating the surrounding eloquent cortex. This makes pre-surgical planning a critical, yet complex and costly, process that increasingly relies on sophisticated, multimodal neuronavigation methods. Electrocorticography (ECoG) constitutes the gold standard for localizing epileptogenic foci and delineating eloquent cortex in this context (Yuan, Y. Chen, and Hirsch, 2012; Jette, Reid, and Wiebe, 2014; Weiss et al., 2024), due to its high spatial resolution (~ 1 mm) and relative immunity to volume conduction artifacts (Branco et al., 2023; Schalk, 2010). However, its invasive nature (craniotomy or subdural electrode implantation) restricts its indication to drug-resistant candidates for resection (Fattorusso et al., 2021; Berg, 2009; Picot et al., 2008; Wiebe and Jette, 2012), limits cortical coverage to the surgical window, and carries risks of hemorrhage, infection, and neurological deficit (Hedegärd et al., 2014; Rolston et al., 2015; Toth et al., 2019). Crucially, ECoG is only available after opening the skull, which limits its utility for initial non-invasive planning. In contrast, scalp electroencephalography (EEG) offers a non-invasive, repeatable, and low-cost pre-surgical modality, but its effective spatial resolution and signal attenuation by the skull prevent it from resolving the underlying cortical distribution with the fidelity required for neurosurgery (Nunez and Srinivasan, 2006; Puce and M. S. Hämäläinen, 2017).

The mathematical bridge between both modalities lies in the electroencephalographic inverse problem. From scalp potentials and a realistic volume conductor model, it is possible to estimate the cortical primary current density (PCD) (Grech et al., 2008; Baillet, 2017; Pascual-Marqui, 1999). The solution is inherently ill-posed (M. Hämäläinen et al., 1993), requiring *a priori* constraints via regularization. Minimum norm (*L*_2_) favors distributed solutions (M. Hämäläinen et al., 1993; Grech et al., 2008), Laplacian constraints (LORETA, eLORETA (Pascual-Marqui et al., 1999; Pascual-Marqui, 2007)) impose spatial coherence, and sparse penalties (*L*_1_, Elastic Net (Tibshirani, 1996; Zou and Hastie, 2005)) promote focal solutions. However, a historical limitation of EEG source localization is the absence of an absolute ground truth, making it difficult to definitively determine which inverse solution is the most accurate.

Despite this limitation, the biophysics of the problem provides a crucial advantage: the PCD underlying the scalp potentials is the exact same biophysical source that generates the cortical potentials measured by ECoG. Therefore, by constructing a specific lead field for ECoG, it is possible to map the estimated PCD directly to a virtual whole-cortex ECoG array. Our working hypothesis is that projecting the estimated sources into the ECoG space can yield precise topographic information highly similar to recorded ECoG, *even if* the underlying inverse solution at the scalp level is not perfectly exact. Furthermore, we hypothesize that while sophisticated, computationally demanding methods may optimize the raw inverse solution, the subsequent projection to ECoG space allows simpler and faster methods to achieve excellent cortical mapping.

Despite the extensive literature on EEG/MEG source localization (Michel et al., 2004; Puce and M. S. Hämäläinen, 2017), the quantitative reconstruction of ECoG potentials from scalp signals has received comparatively scarce attention. Existing works have focused on specific applications without addressing a systematic comparison of estimators under controlled conditions (Pizzo et al., 2019; Scholly et al., 2019; Baillet et al., 2001; Schalk et al., 2007; Schalk, 2010). To address this gap, and given the lack of simultaneous pre-surgical scalp EEG and intra-operative ECoG data that perfectly match a unified forward model, we propose a simulation-to-reality methodology to test the feasibility of this approach. Specifically, this study: (i) constructs a virtual 875-electrode whole-cortex ECoG montage on the standard ICBM152 2023b anatomy; (ii) generates 600 EEG–ECoG pairs with Gaussian sources across the four major lobes and three signal-to-noise ratio (SNR) levels; (iii) compares eight regularization estimators (four *L*_2_-norm and four sparse) across two scalp EEG configurations (19 and 63 channels); and (iv) validates the methodology with simultaneous EEG/ECoG recordings from a *Macaca fuscata*. By evaluating the quality of the estimations at both the source level and the ECoG electrode space, this work provides a quantitative methodological guide for the non-invasive reconstruction of electrocortical maps, ultimately aiding pre-surgical planning in epilepsy.

## 2 Materials and Methods

### 2.1 Anatomical Model and Virtual ECoG Montage

The standard ICBM152 2023b anatomy was employed as the reference model. Virtual ECoG electrodes were automatically positioned on its cortical surface. To achieve this, various placement strategies were tested, including polar distribution by hemisphere, a sagittal grid with simple radial projection, and a scaled Fibonacci sphere to envelop the cortex (Marques et al., 2021), followed by a radial projection toward the brain center with ray-triangle intersection detection (Möller–Trumbore) on the cortical mesh (Möller and Trumbore, 1997). Interhemispheric electrodes were distributed using a uniform sagittal grid with centroid distance filtering, eliminating points with overlap between both populations.

### 2.2 Bioelectrical Modeling and Lead Fields

The forward problem was solved using the Boundary Element Method (BEM) implemented in OpenMEEG 2.4.1 (Gramfort et al., 2010), with three compartments and default conductivity values (scalp, skull, and brain). Lead field matrices (*K*) were computed for the 10-20 (19 channels) and 10-10 (63 channels) EEG distributions, as well as for the complete ECoG montage, all based on the same geometry. Sources were constrained to orientations normal to the cortical surface, and the observation model follows the standard linear relationship *V* = *KJ* + *ε* (Nunez and Srinivasan, 2006), where *V* denotes the measured potentials, *J* the primary current density (PCD), and *ε* the additive noise.

### 2.3 Simulation of Cortical Sources

A total of 600 EEG–ECoG signal pairs were generated (300 per EEG montage). In each simulation, activation centers were selected using the *k*-medoids algorithm, with a focus restricted to the frontal, parietal, temporal, or occipital lobes (based on the Desikan–Killiany atlas). Each focus was modeled as a spatial Gaussian:

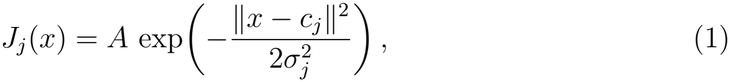

and the total PCD was obtained by linear superposition. Additive white Gaussian noise was added under three signal-to-noise ratio (SNR) configurations: noise-free (∞ dB), medium noise (5 dB EEG / 10 dB ECoG), and low noise (10 dB EEG / 15 dB ECoG), with variance 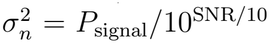; each configuration contributed 100 simulations per montage (25 per lobe).

### 2.4 Inverse Problem Solution

Eight estimators were compared under the generalized Tikhonov regularization framework (Wu and X. Chen, 2010):

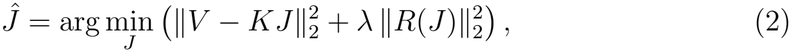

four based on the *L*_2_-norm: Minimum Norm (MN) and depth-weighted Minimum Norm (wMN) (M. Hämäläinen et al., 1993; Grech et al., 2008), LORETA (Pascual-Marqui et al., 1999), and eLORETA (Pascual-Marqui, 2007); and four sparse regularization methods: Lasso (*L*_1_) (Tibshirani, 1996) and Elastic Net (ENET) with *α* = 0.1, 0.5, and 0.9 (Zou and Hastie, 2005). The regularization parameter *λ* was selected using a hybrid Generalized Cross-Validation (GCV)/L-curve strategy over a logarithmic grid of 20 values (Wu and X. Chen, 2010), adapted to each simulation and shared among methods with the same regularization structure.

### 2.5 Reconstruction of ECoG Potentials

The estimated PCD was projected into the ECoG space by solving the forward problem, 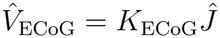, which allowed for the evaluation of reconstruction quality in both source space (*J*) and electrode space (*V*).

### 2.6 Evaluation Metrics

Metrics were defined on a [0, 1] scale, where 1 corresponds to perfect performance. **Localization accuracy** compares the position of the maximum of the true and estimated PCD:

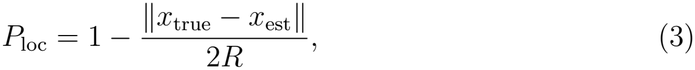

where *R ≈*91.1 mm is the effective cortical radius of the model and 2*R ≈*182.2 mm its maximum cortical extent; this normalization therefore accounts for cortical size and is applied consistently to source-space (*J*) and electrode-space (*V*) localization accuracy. **Blurring accuracy** quantifies the concordance between the spatial extents of both distributions based on their amplitude-weighted mean radii relative to the peak (*r*_true_, *r*_est_):

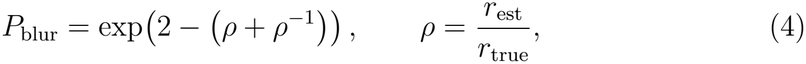

a symmetric form that penalizes both over-dispersion and excessive focalization, reaching its maximum when *ρ* = 1.

### 2.7 Statistical Analysis

Because each simulation was solved with all eight estimators, method was treated as a within-simulation (repeated-measures) factor. For each of the four primary accuracy metrics (*J* and *V* localization and blurring), a linear mixed-effects model was fitted with method, electrode configuration, and their interaction as fixed effects and a random intercept for simulation:

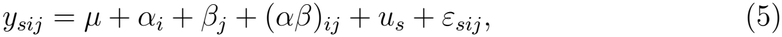

where *s* indexes the 600 simulations, *i* the eight methods, and *j* the two configurations. Wald *χ*^2^ tests were used for fixed effects, and model fit was summarized with marginal and conditional coefficients of determination (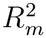and 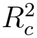). Residual diagnostics indicated non-normality (Shapiro–Wilk *p <* 0.001) and heteroscedasticity across methods (Levene *p <* 0.001) for all four primary models; therefore, because the metrics are bounded on [0, 1], inference was confirmed with cluster-robust standard errors grouped by simulation (Supplementary Table S9). Within each configuration and metric, pairwise method comparisons were performed on paired simulation-level differences using two-sided paired *t*-tests with Holm correction across the 28 method pairs (*α* = 0.05); compact letter displays summarize homogeneous groups. To evaluate noise and lobe dependence, secondary three-way mixed-effects models including method, cerebral lobe, SNR, and all interactions (with a random intercept for simulation) were fitted separately for each configuration for *V* localization and blurring, and method-specific SNR effects were examined with Kruskal–Wallis tests (Holm-adjusted). Marginal lobe and SNR comparisons were performed with Tukey’s HSD on simulation-level means averaged across methods. Data processing was implemented in MATLAB R2023b (Brainstorm v4.0, OpenMEEG 2.4.1), and statistical analysis was performed in Python (SciPy (Virtanen et al., 2020), statsmodels).

### 2.8 Validation with Experimental Data

The methodology was validated using a public dataset from a Japanese macaque (*Macaca fuscata*) with simultaneous EEG (18 channels) and ECoG (128 channels) recordings acquired at 1000 Hz (Wang et al., 2019). Given the computational cost of the original cortical mesh, it was reduced to 5,096 vertices using Farthest Point Sampling, preserving the spatial distribution of the sources. The analysis focused on a 100-sample window (1.2–1.3 s) containing the peak of maximum amplitude in the reference recording, which was treated as a focal epileptiform spike (see Supplementary Fig. S2 for the reference recording). The selection of *λ* and the evaluation followed the same strategy described for the simulations.

## 3 Results

### 3.1 Automatic Placement of ECoG Electrodes

Four electrode positioning strategies were evaluated on the cortical surface (Fig. 1). The last two employed a Fibonacci sphere for the outer layer; the main difference lay in the generation and filtering of the inner layer. The polar distribution by hemisphere (Fig. 1a) produced dense but spatially heterogeneous sampling, with anatomically inconsistent interhemispheric positions. The sagittal grid with simple radial projection (Fig. 1b) improved cortical regularity but did not include any interhemispheric electrodes. The third strategy (Fig. 1c) incorporated a Fibonacci sphere for external electrodes and a uniform inner layer; although it improved cortical distribution, the internal electrodes did not occupy the entire required sagittal plane. Finally, the fourth strategy (Fig. 1d) maintained Fibonacci sampling for external electrodes and combined an internal hexagonal grid with anatomical filtering, achieving complete and quasi-uniform coverage of both the cortical surface and the interhemispheric plane; this variant was adopted as the definitive method.

**Figure 1:**
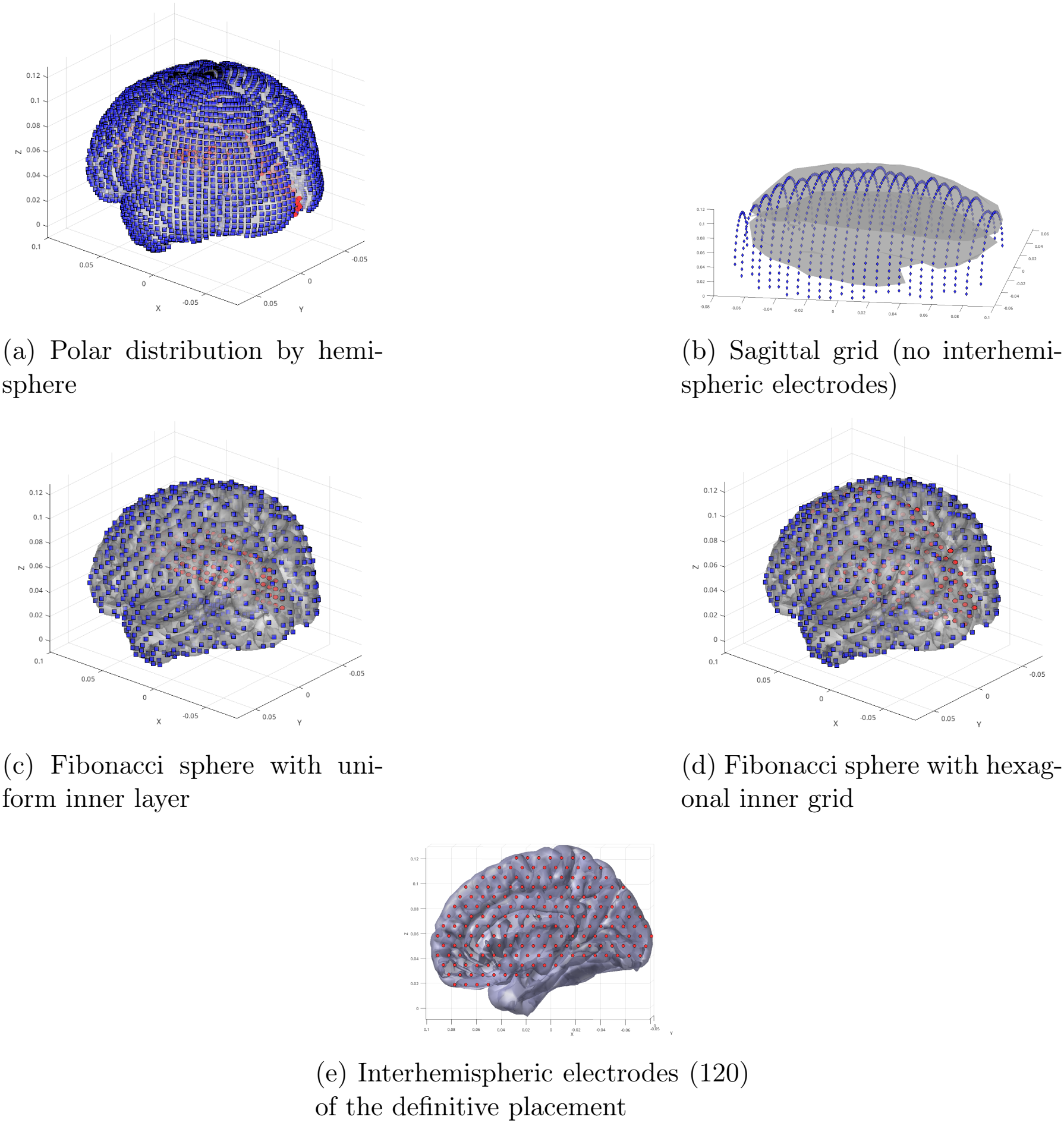
Electrode placement strategies on the cortical surface. (a–d) Four tested configurations. Red: internal/interhemispheric electrodes; blue: external/cortical electrodes. Note that (b) completely lacks interhemispheric electrodes. (e) Detail showing only the internal interhemispheric electrodes (120 electrodes, red) for the definitive placement adopted for the study.

Applied to the ICBM152 2023b model, the definitive method positioned 875 electrodes in total: 755 cortical and 120 interhemispheric. Figure 1e shows exclusively the 120 internal interhemispheric electrodes corresponding to this final selected configuration. The nearest-neighbor distance presented an approximately Gaussian unimodal distribution with modal values between 8 and 10 mm, while maximum distances were concentrated between 140 and 150 mm, bounded by the maximum extent of the model (182 mm), indicating homogeneous spatial occupation without relevant gaps or local accumulations (see Supplementary Fig. S1 for detailed distance distributions).

### 3.2 Estimation of Current Density (*J*)

#### 3.2.1 Effect of Noise Level

Figure 2 shows the localization accuracy and blurring accuracy of *J*, by method and SNR group, for both EEG configurations. In the absence of noise, most methods achieved high localization accuracies (medians between 0.8 and 1.0). The introduction of noise reduced accuracy, particularly for eLORETA and, to a lesser extent, LORETA in 10-20 (medians between 0.45 and 0.73); MN and wMN maintained high but dispersed accuracies, and Lasso and ENET showed intermediate behavior, with partial recovery at the lower noise level.

**Figure 2:**
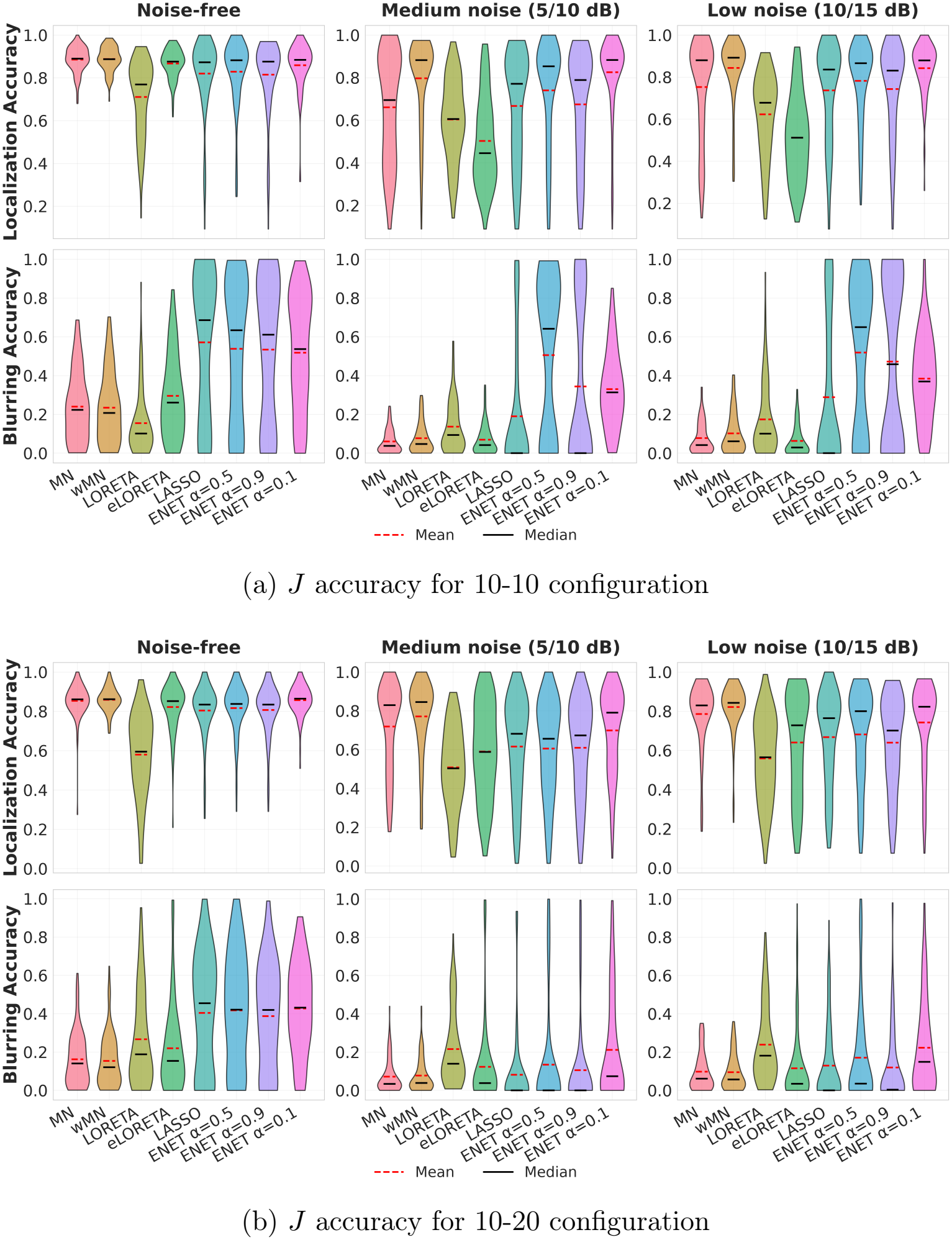
Localization accuracy (left side of each image) and blurring accuracy (right side of each image) of *J*, by method and SNR group. (a) 10-10 configuration (63 channels). (b) 10-20 configuration (19 channels). Dashed line: mean; solid line: median.

Regarding blurring accuracy, MN and wMN presented the lowest values in both configurations (medians *<* 0.25), corresponding to solutions more dispersed than the true source. In 10-10, LORETA and eLORETA showed values similar to the minimum norm family; in 10-20, LORETA’s blurring accuracy increased. Sparse methods showed their highest blurring accuracy under noise-free conditions, decreased markedly at the higher noise level, and partially recovered at the lower noise level, with ENET *α* = 0.5 remaining comparatively stable.

#### 3.2.2 Linear Mixed-Effects Model and *Post-hoc* Comparisons

The linear mixed-effects models showed significant main effects and method*×* configuration interactions for both accuracy metrics (Wald *χ*^2^, *p <* 0.001; Table 1). Both metrics are defined on [0, 1], where higher values indicate better performance: 1 corresponds to exact localization of the activity peak and to a spatial extent identical to that of the true source, respectively. For localization accuracy, the method factor produced the largest effect (*χ*^2^ = 929.67, df = 7), followed by the method *×* configuration interaction (*χ*^2^ = 112.10, df = 7) and the configuration main effect (*χ*^2^ = 11.59, df = 1; model 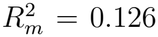, 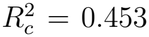). For blurring accuracy: method, *χ*^2^ = 1217.64 (df = 7); configuration, *χ*^2^ = 38.49 (df = 1); interaction, *χ*^2^ = 437.75 (df = 7); model 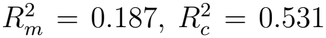. Residual diagnostics indicated non-normality and heteroscedasticity for all metrics (Shapiro–Wilk and Levene *p <* 0.001); when standard errors were clustered by simulation, all effects remained significant at *p <* 0.001 (Supplementary Table S9). The significant interactions justified *post-hoc* analysis by configuration.

**Table 1:** Summary of linear mixed-effects models (method*×* configuration, with a random intercept for simulation; 600 simulations, 8 methods each) for all accuracy metrics. Wald *χ*^2^ statistics and *p*-values are reported. Marginal (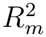) and conditional (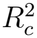) coefficients of determination summarize overall model fit for each metric. All effects were significant at *p <* 0.001.

| Metric | Effect | *χ*<sup>2</sup> (df) | *p*-value | *R*<sub>*m*</sub><sup>2</sup> / *R*<sub>*c*</sub><sup>2</sup> |
|---|---|---|---|---|
| *J* Localization | Method | 929.67 (7) | < 0.001 | 0.126 / 0.453 |
|  | Configuration | 11.59 (1) | < 0.001 |  |
|  | Method × Configuration | 112.10 (7) | < 0.001 |  |
| *J* Blurring | Method | 1217.64 (7) | < 0.001 | 0.187 / 0.531 |
|  | Configuration | 38.49 (1) | < 0.001 |  |
|  | Method × Configuration | 437.75 (7) | < 0.001 |  |
| *V* Localization | Method | 1800.27 (7) | < 0.001 | 0.205 / 0.501 |
|  | Configuration | 13.00 (1) | < 0.001 |  |
|  | Method × Configuration | 93.21 (7) | < 0.001 |  |
| *V* Blurring | Method | 1736.04 (7) | < 0.001 | 0.218 / 0.442 |
|  | Configuration | 13.93 (1) | < 0.001 |  |
|  | Method × Configuration | 77.05 (7) | < 0.001 |  |

For localization accuracy (Table 2), in 10-10 wMN and ENET *α* = 0.1 formed the highest accuracy group (0.84*±* 0.15 and 0.84*±* 0.14); MN, ENET *α* = 0.5*/*0.9, and Lasso occupied overlapping intermediate groups (0.74–0.78); and LORETA and eLORETA showed the lowest accuracy (0.65 *±*0.19 and 0.63 *±*0.24). In 10-20, wMN achieved the highest accuracy (0.82*±* 0.14), followed by MN and ENET *α* = 0.1 (0.77–0.79); eLORETA, Lasso, and ENET *α* = 0.5*/*0.9 formed the intermediate group (0.68–0.70); and LORETA showed the lowest (0.55 *±*0.22). On average, the 10-10 configuration produced higher localization accuracy than 10-20 (0.75 versus 0.71).

**Table 2:** Accuracy metrics for current density (*J*) estimation by method and electrode configuration. Values are on [0, 1] scale; higher values indicate better performance. Mean (SD). Superscript letters within each column indicate homogeneous groups based on two-sided paired *t*-tests of simulation-level differences with Holm correction (*α* = 0.05); methods sharing a letter do not differ significantly.

| Method | 10-10 Configuration |  | 10-20 Configuration |  |
|  | Localization | Blurring | Localization | Blurring |
|---|---|---|---|---|
| MN | 0.766(0.221)<sup>bc</sup> | 0.126(0.144)<sup>e</sup> | 0.786(0.177)<sup>b</sup> | 0.111(0.116)<sup>e</sup> |
| wMN | 0.843(0.151)<sup>a</sup> | 0.138(0.146)<sup>d</sup> | 0.818(0.140)<sup>a</sup> | 0.109(0.113)<sup>e</sup> |
| LORETA | 0.646(0.192)<sup>d</sup> | 0.155(0.161)<sup>d</sup> | 0.549(0.216)<sup>d</sup> | 0.241(0.212)<sup>bc</sup> |
| eLORETA | 0.627(0.242)<sup>d</sup> | 0.143(0.176)<sup>d</sup> | 0.685(0.240)<sup>c</sup> | 0.153(0.221)<sup>d</sup> |
| Lasso | 0.741(0.231)<sup>c</sup> | 0.350(0.402)<sup>c</sup> | 0.696(0.228)<sup>c</sup> | 0.205(0.281)<sup>bcd</sup> |
| ENET *α* = 0.5 | 0.784(0.202)<sup>b</sup> | 0.521(0.382)<sup>a</sup> | 0.702(0.229)<sup>c</sup> | 0.241(0.307)<sup>ab</sup> |
| ENET *α* = 0.9 | 0.744(0.227)<sup>c</sup> | 0.450(0.420)<sup>b</sup> | 0.686(0.230)<sup>c</sup> | 0.204(0.276)<sup>cd</sup> |
| ENET *α* = 0.1 | 0.843(0.140)<sup>a</sup> | 0.411(0.257)<sup>b</sup> | 0.766(0.194)<sup>b</sup> | 0.287(0.269)<sup>a</sup> |

For blurring accuracy (Table 2), in 10-10 ENET *α* = 0.5 presented the highest accuracy (0.52 *±*0.38), followed by ENET *α* = 0.9 (0.45 *±*0.42) and ENET *α* = 0.1 (0.41 *±*0.26), Lasso (0.35*±* 0.40), and a lowest group comprising MN, wMN, LORETA, and eLORETA (0.13–0.16), with MN showing the lowest mean, indicating solutions considerably more dispersed than the true source. In 10-20, ENET *α* = 0.1 showed the highest accuracy (0.29 *±*0.27), overlapping with ENET *α* = 0.5 (0.24 *±*0.31); LORETA, Lasso, and ENET *α* = 0.9 occupied intermediate overlapping groups (0.20–0.24); eLORETA showed 0.15 *±*0.22; and MN and wMN showed the lowest (0.11). Globally, blurring accuracy was higher in 10-10 than in 10-20 (0.29 versus 0.19).

Overall, the results reveal a trade-off between localization and focality: the minimum norm family (MN, wMN) and ENET *α* = 0.1 (L2 dominance) maximized peak localization accuracy but produced the most dispersed solutions; sparse methods (Lasso and ENET) recovered the spatial extent of the source with greater fidelity, with intermediate localization accuracy; and LORETA/eLORETA showed, in this scenario, the lowest localization accuracy, despite their spatial smoothness constraint. The method *×*configuration interaction reflects that the relative ordering of methods is not stable across configurations (e.g., eLORETA moved from the lowest localization accuracy group in 10-10 to the intermediate group in 10-20).

### 3.3 Reconstruction of ECoG Potentials (*V*)

The same accuracy metrics were computed on the cortical potentials *V* reconstructed in the ECoG array.

#### 3.3.1 Effect of Noise Level

Figure 3 shows the localization accuracy and blurring accuracy of *V*, by method and SNR group. In the absence of noise, the localization accuracy of *V* was generally comparable to that observed in *J* across methods. With noise, LORETA maintained the lowest accuracy in both configurations, followed by eLORETA and sparse methods; MN, wMN, and ENET *α* = 0.1 maintained the highest accuracies, albeit with broad distributions.

**Figure 3:**
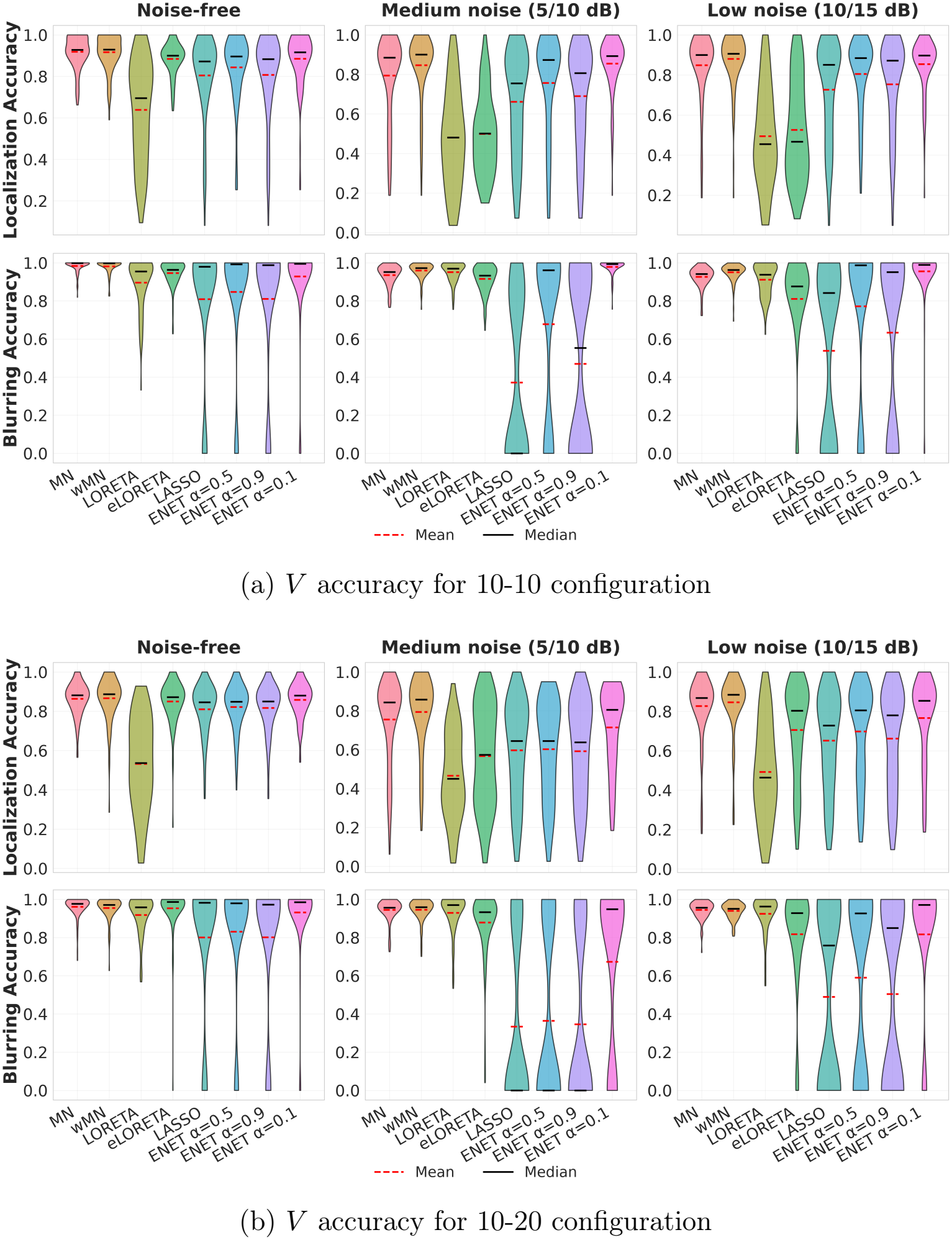
Localization accuracy (left side of each image) and blurring accuracy (right side of each image) of *V* reconstruction, by method and SNR group. (a) 10-10 configuration (63 channels). (b) 10-20 configuration (19 channels). Dashed line: mean; solid line: median.

The blurring accuracy pattern differed from that observed in *J* : the minimum norm family, LORETA, and eLORETA produced reconstructions with spatial extent close to that of the reference recording (medians near 0.9), while sparse methods— particularly Lasso and ENET *α* = 0.9—showed the lowest accuracies in the presence of noise. Their blurring accuracy decreased sharply at the higher noise level and partially recovered at the lower noise level.

#### 3.3.2 Linear Mixed-Effects Model and *Post-hoc* Comparisons

The linear mixed-effects models showed significant main effects and method *×*configuration interactions for both accuracy metrics (Wald *χ*^2^, *p <* 0.001; Table 1). For localization accuracy, the method factor produced the largest effect (*χ*^2^ = 1800.27, df = 7), followed by the interaction (*χ*^2^ = 93.21, df = 7) and the configuration main effect (*χ*^2^ = 13.00, df = 1; model 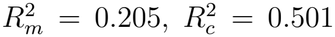). For blurring accuracy: method, *χ*^2^ = 1736.04 (df = 7); configuration, *χ*^2^ = 13.93 (df = 1); interaction, *χ*^2^ = 77.05 (df = 7); model 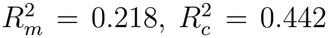. Residual diagnostics indicated non-normality and heteroscedasticity for all metrics (Shapiro–Wilk and Levene *p <* 0.001); when standard errors were clustered by simulation, all effects remained significant at *p <* 0.001 (Supplementary Table S9). The significant interactions justified *post-hoc* analysis by configuration.

For localization accuracy (Table 3), in 10-10 wMN achieved the highest accuracy (0.88 *±* 0.14); MN and ENET *α* = 0.1 formed the next group (0.85 *±* 0.17 and 0.86 *±* 0.14); and ENET *α* = 0.5 (0.80 *±*0.21), ENET *α* = 0.9 (0.75 *±*0.24), Lasso (0.73*±*0.24), eLORETA (0.64*±* 0.26), and LORETA (0.54 *±*0.25) occupied successively lower groups. In 10-20, wMN maintained the highest accuracy (0.84 *±*0.16), followed by MN (0.82 *±*0.17) and ENET *α* = 0.1 (0.78 *±*0.19); eLORETA, ENET *α* = 0.5*/*0.9, and Lasso formed the intermediate group (0.69–0.71); and LORETA maintained the lowest accuracy (0.50 *±*0.24).

**Table 3:**
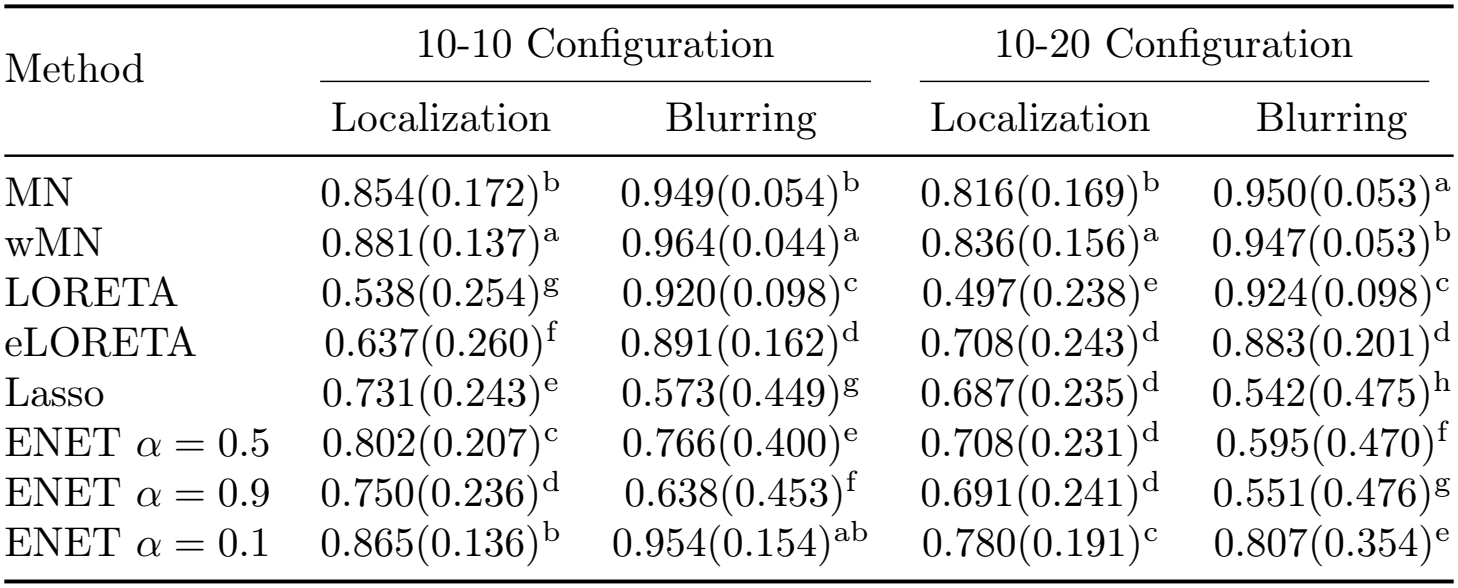
Accuracy metrics for ECoG potential (*V*) reconstruction by method and electrode configuration. Values are on [0, 1] scale; higher values indicate better performance. Mean (SD). Superscript letters within each column indicate homogeneous groups based on two-sided paired *t*-tests of simulation-level differences with Holm correction (*α* = 0.05); methods sharing a letter do not differ significantly.

For blurring accuracy (Table 3), in 10-10 wMN and ENET *α* = 0.1 shared the highest group (0.96 *±*0.04 and 0.95*±* 0.15), with MN (0.95 *±*0.05) also not differing from ENET *α* = 0.1; LORETA (0.92*±* 0.10), eLORETA (0.89 *±*0.16), ENET *α* = 0.5 (0.77 *±*0.40), ENET *α* = 0.9 (0.64 *±*0.45), and Lasso (0.57 *±*0.45) showed successively lower groups. In 10-20, MN and wMN showed the highest accuracies (0.95), followed by LORETA (0.92*±* 0.10), eLORETA (0.88 *±*0.20), ENET *α* = 0.1 (0.81 *±*0.35), ENET *α* = 0.5 (0.60*±* 0.47), ENET *α* = 0.9 (0.55 *±*0.48), and Lasso (0.54 *±*0.48); all pairwise comparisons were significant after Holm correction.

In the secondary three-way mixed-effects models for *V* (Supplementary Tables S1 and S2), all main effects and two-way interactions were significant for localization accuracy in both configurations (*p <* 0.022). For blurring accuracy, method, SNR, method *×*lobe, and method *×*SNR were significant in both configurations (*p <* 0.001), lobe was significant in both configurations (*p* = 0.011 and *p* = 0.009), while lobe × SNR and the three-way interaction were significant only in 10-10 (*p* = 0.009 and *p <* 0.001) and not in 10-20 (*p* = 0.946 and *p* = 0.999). Marginal Tukey comparisons on simulation-level means showed that noise-free accuracy exceeded both noise levels in *V* (*p <* 0.001); 10-20 also distinguished low from medium noise (*p <* 0.014), whereas in 10-10 this difference was not significant (*p* = 0.076 for localization and *p* = 0.360 for blurring; Supplementary Table S8). For localization, frontal accuracy was lower than occipital and parietal accuracy in both configurations (Tukey *p≤* 0.009), whereas no marginal lobe pair reached significance for blurring (Supplementary Table S7). Method-specific Kruskal–Wallis tests confirmed that SNR effects depended on the method (Supplementary Table S10): eLORETA showed the largest effects for localization accuracy in both configurations and for *V* blurring accuracy in 10-20, MN showed the largest effect for *V* blurring accuracy in 10-10, and Lasso and the ENET estimators also showed large effects, particularly for blurring accuracy.

Overall, projection to electrode space inverted the focality pattern observed in *J* : the minimum norm family and LORETA/eLORETA achieved the highest blurring accuracies (extensions similar to those of the reference recording), while Lasso and ENET *α* = 0.9 produced reconstructions more focal than required, with intermediate localization accuracy. This is consistent with the tendency of *L*_1_ penalties to concentrate energy in few coefficients, a property that persists after projection to electrode space. The 10-20 configuration produced slightly lower localization accuracies than 10-10 for most methods (except eLORETA) and reduced the blurring accuracy of sparse methods.

### 3.4 Validation with Experimental Data

The methodology was validated with simultaneous EEG (18 channels) and ECoG (128 channels) recordings from a Japanese macaque (*Macaca fuscata*) (Wang et al., 2019).

Figure 4 presents the distributions of localization accuracy and blurring accuracy for the different estimators. For localization accuracy (left panel), *L*_2_-norm-based methods (LORETA, MN, and eLORETA) exhibited the highest accuracies, indicating high capacity to identify the region of maximum cortical activation. Sparse regularization approaches (Lasso and ENET with *α* = 0.9), in contrast, showed systematically lower accuracies and broader distributions, behavior consistent with the tendency of *L*_1_ penalties to displace local maxima when stabilization of the inverse solution requires intense penalization on reduced meshes with physiological noise.

**Figure 4:**
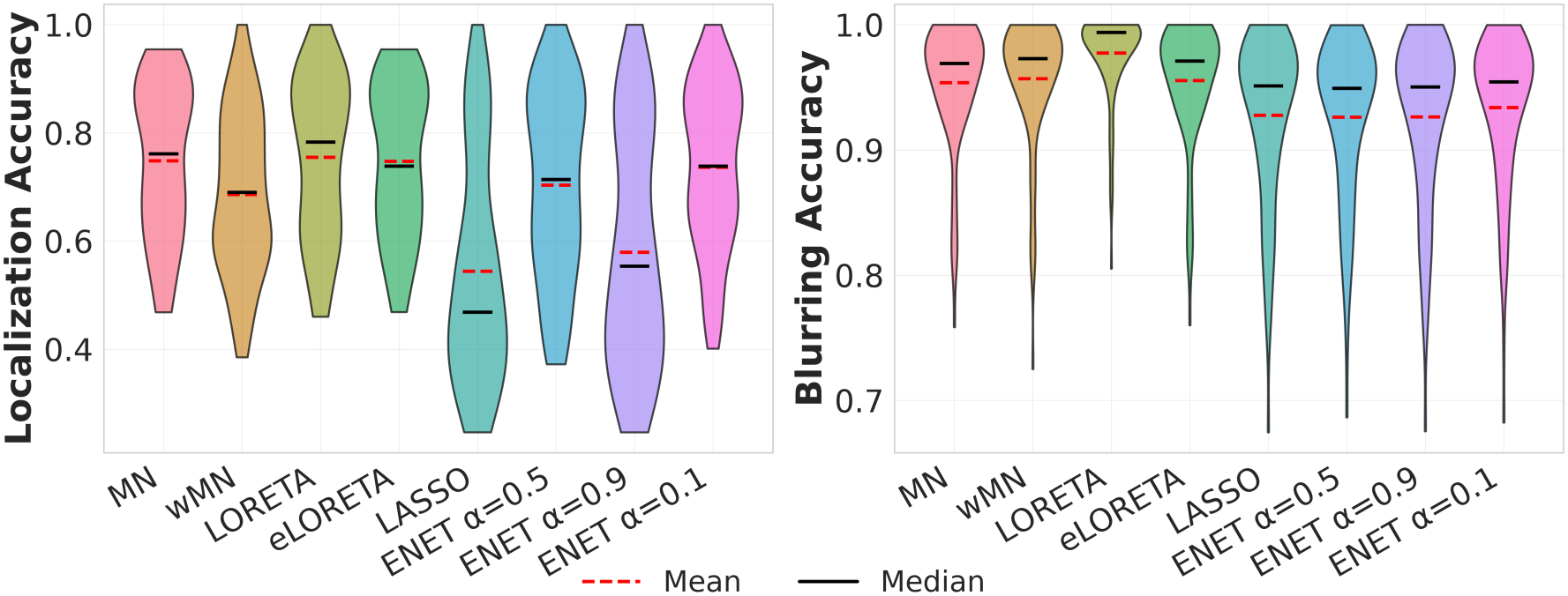
Distributions of localization accuracy (left) and blurring accuracy (right) for ECoG reconstruction from experimental macaque data. Values close to 1 indicate better performance; dashed lines represent the global mean of each metric.

Regarding spatial extent (right panel), all estimators presented blurring accuracies close to unity (medians *≥*0.949), indicating that the spatial dispersion of the reconstructed solution was comparable to that of the reference recording, regardless of the method family. A cross-cutting finding was the limited recovery of signal amplitude (visibility *<* 0.50 for most estimators, except MN and eLORETA at *≈*0.60), underestimation inherent to ill-posed inverse problems solved via penalized least squares (Vega-Hernández et al., 2008), particularly marked in sparse methods due to the intensity of the required penalization.

Overall, the results indicate that the methodology is viable for cortical topographic mapping and identification of regions of interest, with mean localization errors of 16.5–21.1 mm for the *L*_2_ estimators (16.5–17.0 mm for LORETA, MN, and eLORETA; 21.1 mm for wMN). Quantitative reconstruction of intracranial signal magnitude, in contrast, remains limited under the classical regularization framework, suggesting that the immediate clinical utility of the approach lies in planning surgical entry points rather than exact delineation of resection margins.

## 4 Discussion

### 4.1 Inversion of the Focality Pattern in Electrode Space

The most significant finding of this study, and the direct confirmation of our working hypothesis, is the structural inversion of the blurring pattern when projecting the estimated primary current density into the virtual ECoG space. While source space (*J*) estimation inherently penalizes spatial extent to achieve peak localization, the subsequent projection to the ECoG electrode space (*V*) reverses this dynamic.

The minimum norm family (MN, wMN) and LORETA/eLORETA, which produced the most dispersed and seemingly imprecise solutions in *J*, achieved the highest topographical fidelity in *V* (blurring accuracy 0.88–0.96). Conversely, sparse methods (Lasso, ENET *α≥* 0.5), which preserved spatial extent in the source space, generated excessively focal and abrupt potential fields in the ECoG space (0.54–0.77).

This inversion is fundamentally explained by the biophysics of the forward operator *K*_ECoG_. The projection of a dispersed, low-amplitude cortical distribution— characteristic of *L*_2_ regularization—through the lead field matrix acts as a spatial low-pass filter, producing a smooth, extensive potential pattern on the cortical surface that closely resembles the true reference ECoG recording. In contrast, a solution concentrated on few vertices generates a highly localized potential field incompatible with the true spatial extent of the intracranial recording (Baillet, 2017). This demonstrates a crucial paradigm shift for pre-surgical planning: sophisticated, computationally demanding sparse methods that optimize the raw inverse solution in source space are actually counterproductive for cortical mapping. Simpler, faster *L*_2_-based methods are preferable and achieve excellent virtual ECoG reconstructions.

### 4.2 Source Space Baseline and Method Selection

To contextualize the ECoG space findings, it is necessary to briefly address the baseline behavior in the source space (*J*), which aligns with the established bias-variance trade-off in regularized linear inverse problems (Michel et al., 2004). The minimum norm family and ENET *α* = 0.1 maximized peak localization accuracy (0.77–0.84 in 10-10) at the expense of spatial dispersion, a known consequence of *L*_2_ penalization distributing energy across the cortical basis (M. Hämäläinen et al., 1993). Conversely, Lasso and ENET *α≥* 0.5 recovered spatial extent more faithfully (blurring accuracy 0.35–0.52 in 10-10 and 0.20–0.24 in 10-20) but showed intermediate localization accuracy (0.69–0.78) due to the aggressive coefficient shrinkage of *L*_1_ penalties (Tibshirani, 1996).

Notably, LORETA and eLORETA showed the lowest localization accuracy in most conditions (0.55–0.68). Despite their Laplacian smoothness constraints, the spatial Gaussians used in our simulations (single peak with monotonic decay) interact with the second-order continuity imposed by these methods, artificially widening the estimated source (Pascual-Marqui et al., 1999). The mean localization errors observed for MN and wMN (28.6–42.6 mm; medians 20.5–28.3 mm) are consistent with the limited spatial resolution of scalp EEG under realistic noise conditions (Michel et al., 2004; Baillet, 2017), and the superiority of wMN over MN confirms the critical role of depth bias correction (M. Hämäläinen et al., 1993; Gramfort et al., 2010).

However, as demonstrated in the preceding subsection, these source-space limitations are largely mitigated when the ultimate goal is the topographic reconstruction of the ECoG potentials.

### 4.3 Practical Robustness: Electrode Density and Noise

From a translational perspective, the methodology demonstrated robust performance across varying practical acquisition conditions. On average, increasing the scalp EEG density from the standard 10-20 (19 channels) to the 10-10 (63 channels) configuration improved both localization and blurring accuracies. However, the configuration effect was statistically significant but modest in magnitude: mean differences between montages averaged across methods did not exceed 0.093 on the [0, 1] scale (individual method-level differences reached up to 0.280), and the full models had marginal 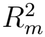 values of 0.126–0.218, indicating that while higher density reduces the ambiguity of the inverse problem, it does not eliminate the fundamental methodological trade-offs. This is a highly relevant clinical finding: it suggests that the transition from 19 to 63 channels provides an incremental gain that must be weighed against the increased cost and preparation time in the operating room or epilepsy monitoring unit, and that a standard 10-20 setup still yields useful topographic maps when processed with the appropriate estimators. Furthermore, the significant method *×*configuration interaction indicates that the relative performance of estimators (e.g., eLORETA improving in 10-20) is configuration-dependent, reinforcing the need to validate tools under the specific hardware setup of each clinical center.

Regarding signal quality, accuracy varied significantly with SNR, and the significant method *×*SNR interactions in the secondary models (Supplementary Tables S1, S2, and S10) confirmed that noise sensitivity was method- and metric-dependent. eLORETA showed pronounced degradation under noise, particularly in localization accuracy, likely due to the amplification of high-frequency artifacts by its spatial derivatives. In contrast to an earlier interpretation, sparse methods did not show a monotonic paradoxical improvement with increasing noise: their blurring accuracy decreased at the higher noise level and partially recovered at the lower noise level, with a non-monotonic pattern that was strongest for Lasso and ENET *α* = 0.9. This likely reflects a combination of *L*_1_ sparsity and variable selection under noise (Tibshirani, 1996), but the present design does not isolate its mechanism. In the final *V* space, noise sensitivity was likewise method- and configuration-dependent: eLORETA showed the largest SNR effect on localization accuracy in both configurations (*H* = 138.6 in 10-10 and *H* = 60.4 in 10-20), whereas sparse methods showed smaller effects in 10-10 but substantial effects in 10-20 (e.g., Lasso *H* = 16.4 and 42.7, respectively; Supplementary Table S10). Therefore, the data do not support a general noise-robustness advantage of *L*_2_ over sparse estimators. Lobe-related differences were also significant in the full models and interacted with method and SNR, although marginal comparisons reached significance only for localization accuracy (Supplementary Tables S7 and S3–S6), suggesting that anatomical location modulates performance primarily through its interaction with the estimator.

### 4.4 Experimental Validation and Direct Clinical Translation

The simulation-to-reality pipeline was validated using simultaneous EEG/ECoG recordings from a *Macaca fuscata*, confirming the translational viability of the approach for cortical topographic mapping. The *L*_2_ estimators achieved the highest localization accuracies, with mean localization errors of 16.5–21.1 mm (16.5–17.0 mm for LORETA, MN, and eLORETA; 21.1 mm for wMN). In the context of epilepsy neurosurgery, a localization precision of approximately 16.5–21.1 mm is highly valuable for initial non-invasive planning: it is sufficient to identify the general region of interest, plan the size and location of the craniotomy, and select optimal entry points for invasive stereotactic electrodes.

However, the experimental data also highlighted a fundamental limitation: the limited recovery of signal amplitude (visibility *<* 0.50 for most estimators, except MN and eLORETA at *≈*0.60). This underestimation is an inherent consequence of Tikhonov regularization, which introduces a shrinkage bias proportional to the parameter *λ* (Wu and X. Chen, 2010; Michel et al., 2004). Because the method cannot accurately quantify the absolute magnitude of the intracranial signal, it cannot replace intraoperative ECoG for the exact delineation of resection margins. Therefore, the clinical utility of this virtual ECoG reconstruction is strictly complementary; it serves as a powerful, non-invasive precursor that optimizes the surgical strategy before the skull is opened, rather than a definitive substitute for invasive electrocortical mapping.

### 4.5 Limitations and Future Perspectives

Several limitations of this study must be considered for future clinical translation. First, the simulated sources were modeled as spatial Gaussians with normal orientation; tangential sources, multifocal distributions, or complex activation patterns (e.g., traveling waves) could alter the relative performance of the estimators. Second, the three-compartment BEM volume model with fixed conductivities simplifies the biophysics compared to finite element models that account for white matter anisotropy or individualized skull conductivity (Gramfort et al., 2010). Third, the virtual ECoG montage assumes perfect electrode-cortex contact, ignoring the interposition of cerebrospinal fluid or motion artifacts present in actual intraoperative recordings. Finally, the experimental validation was restricted to a single animal subject and a reduced cortical mesh (5,096 vertices), which may underestimate high spatial frequency sources; generalization to human multichannel recordings with diverse pathologies requires further studies.

Future research will focus on overcoming these limitations to advance toward real-time clinical deployment. Incorporating nonlinear regularizations based on deep learning (e.g., generative adversarial networks or variational autoencoders) could overcome the amplitude shrinkage bias inherent to quadratic regularization by learning *a priori* source distributions directly from large ECoG databases. Extending the forward model to individualized patient geometries (using high-resolution MRI) and integrating multimodal constraints (fMRI, MEG) will further reduce inverse problem ambiguity. From an engineering standpoint, achieving computation times compatible with intraoperative neuronavigation will require optimizing lead field calculations through reduced-order methods or multigrid approximations, ultimately paving the way for real-time virtual ECoG mapping in the operating room.

## 5 Conclusions

This work successfully establishes a simulation-to-reality neurocomputational methodology to reconstruct virtual whole-cortex ECoG potentials from non-invasive scalp EEG, addressing the critical need for initial, non-invasive pre-surgical planning in drug-resistant epilepsy. By generating a comprehensive virtual 875-electrode ECoG montage and evaluating multiple inverse estimators across simulated and experimental datasets, we confirmed our working hypothesis: projecting estimated primary current density into the ECoG electrode space yields highly faithful topographic reconstructions. This approach effectively bridges the spatial resolution gap between scalp EEG and intraoperative ECoG, even when the underlying raw inverse solution at the scalp level is not perfectly exact.

A central finding of this study is the structural inversion of the focality pattern when transitioning from source space to the ECoG electrode space. While source-level estimation reveals an inherent trade-off between peak localization and spatial extent—where minimum norm estimators and ENET *α* = 0.1 maximize localization, and stronger sparse methods (Lasso, ENET *α≥* 0.5) better preserve spatial extent— this pattern is inverted upon projection. In the ECoG space, *L*_2_-norm estimators (MN, wMN, LORETA, eLORETA) produced topographically faithful, well-blurred reconstructions (blurring 0.88–0.96), whereas ENET *α* = 0.1 approached this performance in 10-10 (0.95) but showed lower blurring in 10-20 (0.81). Highly sparse methods (Lasso and ENET *α≥* 0.5) generated excessively focal fields incompatible with the true cortical extent. Therefore, for non-invasive cortical mapping applications, the *L*_2_ family and mild sparse regularization (*α* = 0.1) represent the preferred choices, with the *L*_2_ family offering the most consistent performance across electrode configurations.

The methodology demonstrated robust performance across varying acquisition and noise conditions. On average, increasing scalp EEG density from the 10-20 (19 channels) to the 10-10 (63 channels) configuration improved both localization and blurring accuracies, although the effect was modest in magnitude, indicating that while more sensors reduce inverse problem ambiguity, the fundamental methodological trade-offs persist. Noise significantly affected accuracy in a method-dependent manner, as reflected by the significant method*×* SNR interactions. Notably, eLORETA and LORETA exhibited greater sensitivity to noise, whereas sparse methods showed a non-monotonic reduction in blurring accuracy under noisy conditions rather than a consistent paradoxical improvement. Crucially, the method *×*configuration interaction highlights that estimator selection must be rigorously validated under the specific electrode configuration used in clinical practice.

Experimental validation using simultaneous EEG/ECoG recordings from a *Macaca fuscata* confirmed the translational viability of this approach for cortical topographic mapping, with mean localization errors of 16.5–21.1 mm for *L*_2_ estimators (16.5–17.0 mm for LORETA, MN, and eLORETA; 21.1 mm for wMN). However, the inherent amplitude underestimation characteristic of quadratic regularization limits the method’s capacity for the absolute quantification of intracranial signal magnitude. Consequently, the immediate clinical utility of this virtual ECoG reconstruction lies in guiding initial surgical approaches (such as identifying regions of interest, selecting optimal craniotomy sites, and planning stereotactic electrode entry points) rather than replacing intraoperative ECoG for the exact delineation of resection margins. Ultimately, these results provide a quantitative, clinically actionable guide for inverse problem estimator selection and establish a robust methodological foundation for advancing non-invasive neuroimaging tools in epilepsy neurosurgery.

## Declarations

### Data Availability Statement

The experimental simultaneous EEG/ECoG data utilized in this study are openly available from the Neurotycho project repository (http://www.neurotycho.org/eeg-and-ecog-simultaneous-recording). The computational code and synthetic datasets generated during the simulations are available from the corresponding author upon reasonable request.

### Ethics Approval Statement

The experimental data used in this study were obtained from the publicly available Neurotycho dataset, which was acquired in accordance with the ethical standards of the RIKEN ethics committee and the relevant guidelines for the care and use of laboratory animals. As this study consists of a secondary computational analysis of anonymized, publicly available data, no additional local institutional ethical approval was required.

### Funding Statement

This research was funded by the NeuroPlanus project of the Cuban Neuroscience Center (CNEURO).

### Conflict of Interest Disclosure

The authors declare that a patent application is pending for the methodology described in this work. Apart from this, there are no other conflicts of interest to disclose.

### Author Contributions (CRediT)

**Antonio Elias Sánchez Soto:** Conceptualization, Methodology, Software, Formal analysis, Investigation, Data Curation, Writing – original draft, Visualization. **Eduardo Martinez Montes:** Conceptualization, Methodology, Validation, Supervision, Writing – review & editing. All authors have read and agreed to the published version of the manuscript.

## Notes

https://neurotycho.org/eeg-and-ecog-simultaneous-recording

