## Supplementary Materials for "Predicting pre-surgical Electrocorticography from non-invasive Electroencephalography for surgical planning in drug-resistant epilepsy"


---

### Supplementary Figure S1: Distance Distributions of Definitive Electrode Placement

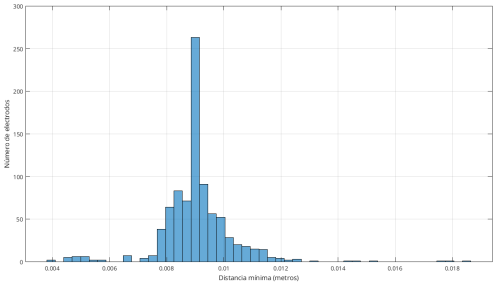


**(a)** Nearest-neighbor distance

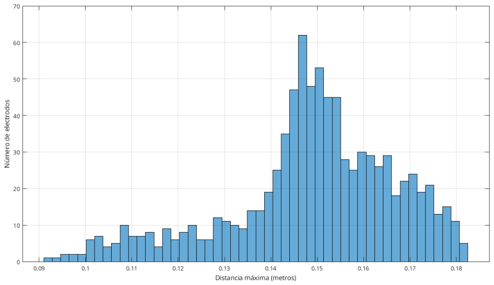


**(b)** Maximum distance

**Figure S1:** Distance distributions of the definitive electrode placement on the ICBM152 2023b model (875 electrodes). **(a)** Nearest-neighbor distance showing an approximately Gaussian unimodal distribution with modal values between 8 and 10 mm. **(b)** Maximum distances concentrated between 140 and 150 mm, bounded by the maximum extent of the model (182 mm, dashed line).

### Supplementary Figure S2: Reference Recording for Experimental Validation

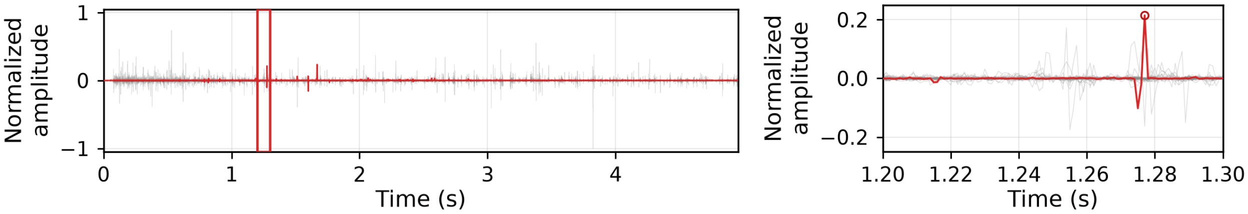


**(a)** Full reference recording.

**(b)** Evaluation window (1.2–1.3 s).

**Figure S2:** Reference ECoG recording used in the experimental validation (128 channels; traces normalized by the global maximum absolute amplitude). **(a)** Full recording; the red trace highlights the channel containing the maximum-amplitude peak within the evaluation window, and the red box marks the 1.2–1.3 s window. **(b)** Zoomed view of the 101 time points (100 samples, 1.2–1.3 s) used for ECoG reconstruction evaluation; the open circle marks the peak of maximum amplitude (normalized amplitude $\approx 0.215$ at 1.277 s), treated as a focal epileptiform spike.

### Supplementary Figure S3: Reconstruction Accuracy by Cerebral Lobe (10-10)

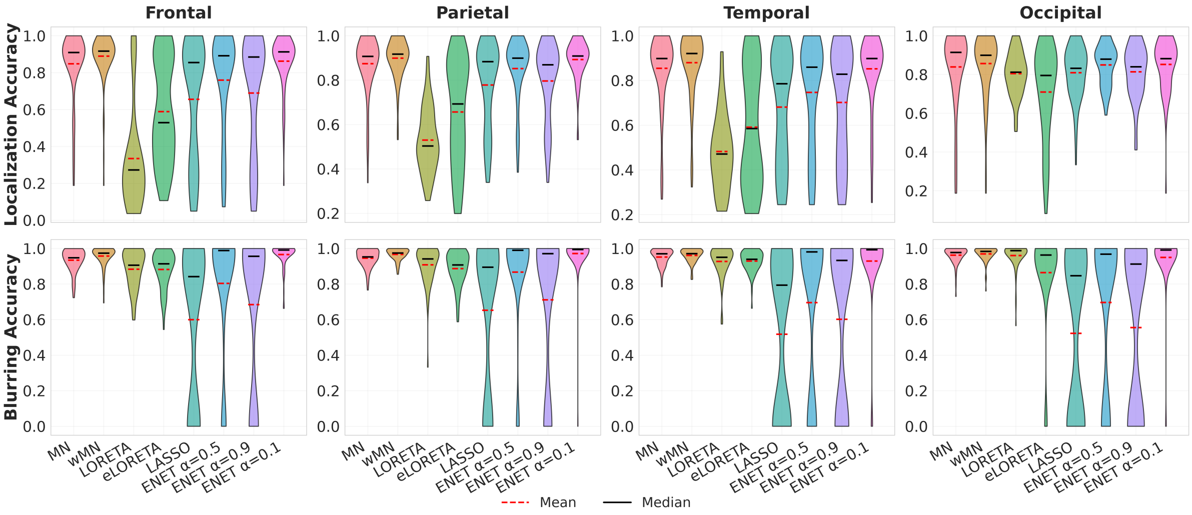


**Figure S3:** Localization accuracy (top row) and blurring accuracy (bottom row) of the reconstructed ECoG potentials $V$ by method and cerebral lobe for the 10-10 configuration (63 channels). Columns: Frontal, Parietal, Temporal, Occipital. Values are on $[0, 1]$; higher is better. Dashed line: mean; solid line: median.

### Supplementary Figure S4: Reconstruction Accuracy by Cerebral Lobe (10-20)

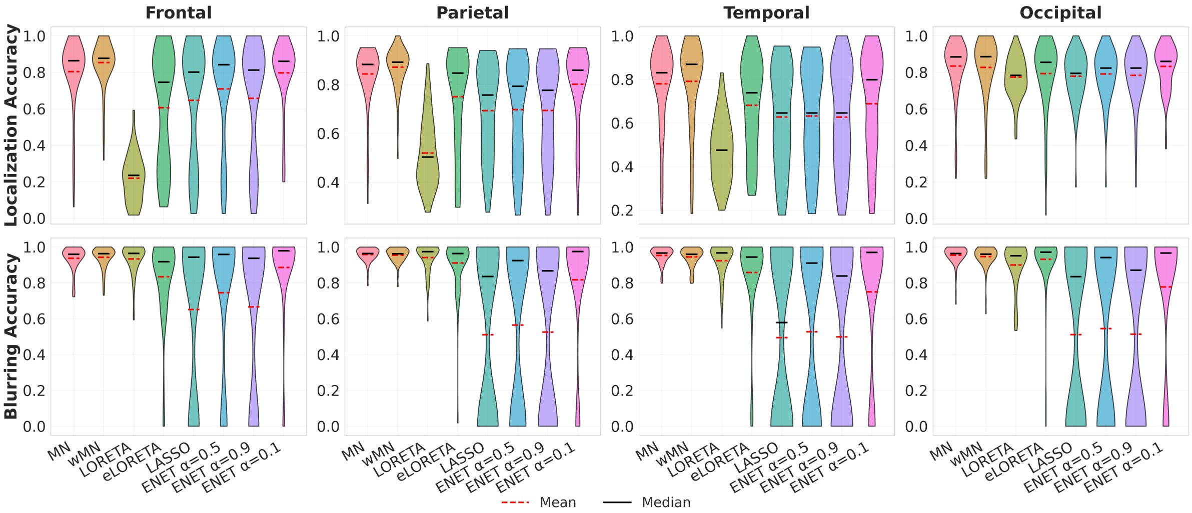


**Figure S4:** Localization accuracy (top row) and blurring accuracy (bottom row) of the reconstructed ECoG potentials $V$ by method and cerebral lobe for the 10-20 configuration (19 channels). Columns: Frontal, Parietal, Temporal, Occipital. Values are on $[0, 1]$; higher is better. Dashed line: mean; solid line: median.

### Supplementary Table S1: Mixed-Effects Model by Method, Lobe and SNR

#### Localization Accuracy ($V$)

**Table S1:** Linear mixed-effects model (method $\times$ lobe $\times$ SNR, with a random intercept for simulation; 25 simulations per cell and 8 methods per simulation, 2,400 observations per configuration) for *localization accuracy* of the reconstructed ECoG potentials $V$. Wald $\chi^2$ statistics with degrees of freedom and separate $p$-values are reported for each configuration. † denotes non-significant effects ($p \geq 0.05$).

| Effect | 10-10 | | 10-20 | |
| --- | --- | --- | --- | --- |
| | $\chi^2$ (df) | $p$-value | $\chi^2$ (df) | $p$-value |
| Method | 1333.91 (7) | $< 0.001$ | 1108.39 (7) | $< 0.001$ |
| Lobe | 40.66 (3) | $< 0.001$ | 58.43 (3) | $< 0.001$ |
| SNR | 75.40 (2) | $< 0.001$ | 84.19 (2) | $< 0.001$ |
| Method $\times$ Lobe | 330.89 (21) | $< 0.001$ | 458.22 (21) | $< 0.001$ |
| Method $\times$ SNR | 248.71 (14) | $< 0.001$ | 138.05 (14) | $< 0.001$ |
| Lobe $\times$ SNR | 25.17 (6) | $< 0.001$ | 14.87 (6) | 0.021 |
| Method $\times$ Lobe $\times$ SNR | 148.27 (42) | $< 0.001$ | 72.09 (42) | 0.003 |

Model fit: 10-10 $R_m^2 = 0.449$, $R_c^2 = 0.615$; 10-20 $R_m^2 = 0.420$, $R_c^2 = 0.631$.

### Supplementary Table S2: Mixed-Effects Model by Method, Lobe and SNR

#### Blurring Accuracy ($V$)

**Table S2:** Linear mixed-effects model (method × lobe × SNR, with a random intercept for simulation; 25 simulations per cell and 8 methods per simulation, 2,400 observations per configuration) for *blurring accuracy* of the reconstructed ECoG potentials $V$. Wald $\chi^2$ statistics with degrees of freedom and separate $p$-values are reported for each configuration. † denotes non-significant effects ($p \geq 0.05$).

| Effect | 10-10 | | 10-20 | |
| --- | --- | --- | --- | --- |
| | $\chi^2$ (df) | $p$-value | $\chi^2$ (df) | $p$-value |
| Method | 964.13 (7) | $< 0.001$ | 1151.48 (7) | $< 0.001$ |
| Lobe | 11.20 (3) | 0.011 | 11.50 (3) | 0.009 |
| SNR | 37.21 (2) | $< 0.001$ | 75.04 (2) | $< 0.001$ |
| Method × Lobe | 92.67 (21) | $< 0.001$ | 85.01 (21) | $< 0.001$ |
| Method × SNR | 263.13 (14) | $< 0.001$ | 315.80 (14) | $< 0.001$ |
| Lobe × SNR | 17.20 (6) | 0.009 | 1.69 (6) | 0.946 † |
| Method × Lobe × SNR | 78.49 (42) | $< 0.001$ | 16.87 (42) | 0.999 † |

Model fit: 10-10 $R_m^2 = 0.341$, $R_c^2 = 0.490$; 10-20 $R_m^2 = 0.360$, $R_c^2 = 0.558$.

### Supplementary Table S3: Localization Accuracy by Method and Lobe

#### 10-10 Configuration

**Table S3:** Localization accuracy of the reconstructed ECoG potentials $V$ by method and cerebral lobe for the 10-10 configuration (63 channels; 75 simulations per lobe and method). Values are on $[0, 1]$, mean (SD). Superscript letters within each row indicate homogeneous lobe groups according to Tukey HSD ($\alpha = 0.05$).

| Method | Frontal | Parietal | Temporal | Occipital |
| --- | --- | --- | --- | --- |
| MN | $0.848(0.184)^{a}$ | $0.874(0.132)^{a}$ | $0.854(0.166)^{a}$ | $0.839(0.198)^{a}$ |
| wMN | $0.890(0.134)^{a}$ | $0.899(0.090)^{a}$ | $0.880(0.151)^{a}$ | $0.856(0.160)^{a}$ |
| LORETA | $0.335(0.285)^{c}$ | $0.530(0.145)^{b}$ | $0.482(0.170)^{b}$ | $0.805(0.114)^{a}$ |
| eLORETA | $0.589(0.276)^{b}$ | $0.657(0.240)^{ab}$ | $0.591(0.266)^{b}$ | $0.710(0.241)^{a}$ |
| Lasso | $0.656(0.321)^{c}$ | $0.778(0.192)^{ab}$ | $0.681(0.250)^{bc}$ | $0.809(0.138)^{a}$ |
| ENET $\alpha = 0.5$ | $0.759(0.273)^{b}$ | $0.852(0.144)^{a}$ | $0.747(0.239)^{b}$ | $0.849(0.104)^{a}$ |
| ENET $\alpha = 0.9$ | $0.690(0.315)^{c}$ | $0.796(0.175)^{ab}$ | $0.702(0.252)^{bc}$ | $0.814(0.138)^{a}$ |
| ENET $\alpha = 0.1$ | $0.862(0.145)^{a}$ | $0.893(0.090)^{a}$ | $0.852(0.164)^{a}$ | $0.852(0.135)^{a}$ |

### Supplementary Table S4: Localization Accuracy by Method and Lobe

#### 10-20 Configuration

**Table S4:** Localization accuracy of the reconstructed ECoG potentials $V$ by method and cerebral lobe for the 10-20 configuration (19 channels; 75 simulations per lobe and method). Values are on $[0, 1]$, mean (SD). Superscript letters within each row indicate homogeneous lobe groups according to Tukey HSD ($\alpha = 0.05$).

| Method | Frontal | Parietal | Temporal | Occipital |
| --- | --- | --- | --- | --- |
| MN | $0.804(0.194)^{a}$ | $0.844(0.120)^{a}$ | $0.780(0.190)^{a}$ | $0.834(0.155)^{a}$ |
| wMN | $0.853(0.128)^{ab}$ | $0.872(0.083)^{a}$ | $0.791(0.200)^{b}$ | $0.827(0.178)^{ab}$ |
| LORETA | $0.219(0.129)^{c}$ | $0.520(0.141)^{b}$ | $0.476(0.148)^{b}$ | $0.774(0.112)^{a}$ |
| eLORETA | $0.606(0.309)^{c}$ | $0.750(0.203)^{ab}$ | $0.681(0.214)^{bc}$ | $0.793(0.190)^{a}$ |
| Lasso | $0.647(0.316)^{b}$ | $0.694(0.192)^{ab}$ | $0.627(0.234)^{b}$ | $0.779(0.134)^{a}$ |
| ENET $\alpha = 0.5$ | $0.709(0.284)^{ab}$ | $0.697(0.213)^{ab}$ | $0.632(0.237)^{b}$ | $0.791(0.140)^{a}$ |
| ENET $\alpha = 0.9$ | $0.658(0.313)^{b}$ | $0.694(0.206)^{ab}$ | $0.627(0.238)^{b}$ | $0.784(0.152)^{a}$ |
| ENET $\alpha = 0.1$ | $0.797(0.194)^{a}$ | $0.802(0.164)^{a}$ | $0.689(0.237)^{b}$ | $0.833(0.123)^{a}$ |

### Supplementary Table S5: Blurring Accuracy by Method and Lobe

#### 10-10 Configuration

**Table S5:** Blurring accuracy of the reconstructed ECoG potentials $V$ by method and cerebral lobe for the 10-10 configuration (63 channels; 75 simulations per lobe and method). Values are on $[0, 1]$, mean (SD). Superscript letters within each row indicate homogeneous lobe groups according to Tukey HSD ($\alpha = 0.05$).

| Method | Frontal | Parietal | Temporal | Occipital |
|---|---|---|---|---|
| MN | $0.934(0.065)^{b}$ | $0.946(0.052)^{ab}$ | $0.952(0.047)^{ab}$ | $0.963(0.048)^{a}$ |
| wMN | $0.957(0.057)^{a}$ | $0.967(0.034)^{a}$ | $0.961(0.039)^{a}$ | $0.970(0.041)^{a}$ |
| LORETA | $0.883(0.107)^{c}$ | $0.908(0.105)^{bc}$ | $0.927(0.089)^{ab}$ | $0.960(0.072)^{a}$ |
| eLORETA | $0.882(0.104)^{a}$ | $0.887(0.095)^{a}$ | $0.929(0.059)^{a}$ | $0.864(0.283)^{a}$ |
| Lasso | $0.600(0.438)^{a}$ | $0.652(0.434)^{a}$ | $0.518(0.456)^{a}$ | $0.523(0.462)^{a}$ |
| ENET $\alpha = 0.5$ | $0.803(0.362)^{ab}$ | $0.868(0.308)^{a}$ | $0.696(0.452)^{b}$ | $0.696(0.439)^{b}$ |
| ENET $\alpha = 0.9$ | $0.684(0.434)^{a}$ | $0.711(0.425)^{a}$ | $0.602(0.469)^{a}$ | $0.555(0.473)^{a}$ |
| ENET $\alpha = 0.1$ | $0.966(0.067)^{a}$ | $0.972(0.117)^{a}$ | $0.930(0.224)^{a}$ | $0.950(0.162)^{a}$ |

### Supplementary Table S6: Blurring Accuracy by Method and Lobe

#### 10-20 Configuration

**Table S6:** Blurring accuracy of the reconstructed ECoG potentials $V$ by method and cerebral lobe for the 10-20 configuration (19 channels; 75 simulations per lobe and method). Values are on $[0, 1]$, mean (SD). Superscript letters within each row indicate homogeneous lobe groups according to Tukey HSD ($\alpha = 0.05$).

| Method | Frontal | Parietal | Temporal | Occipital |
| --- | --- | --- | --- | --- |
| MN | $0.937(0.068)^{a}$ | $0.958(0.038)^{a}$ | $0.953(0.045)^{a}$ | $0.954(0.054)^{a}$ |
| wMN | $0.943(0.059)^{a}$ | $0.954(0.039)^{a}$ | $0.944(0.052)^{a}$ | $0.946(0.060)^{a}$ |
| LORETA | $0.933(0.083)^{ab}$ | $0.941(0.078)^{a}$ | $0.924(0.095)^{ab}$ | $0.900(0.125)^{b}$ |
| eLORETA | $0.834(0.224)^{b}$ | $0.911(0.141)^{ab}$ | $0.858(0.251)^{ab}$ | $0.931(0.154)^{a}$ |
| Lasso | $0.651(0.442)^{a}$ | $0.510(0.483)^{a}$ | $0.494(0.484)^{a}$ | $0.511(0.484)^{a}$ |
| ENET $\alpha = 0.5$ | $0.745(0.401)^{a}$ | $0.564(0.478)^{ab}$ | $0.528(0.485)^{b}$ | $0.545(0.487)^{b}$ |
| ENET $\alpha = 0.9$ | $0.666(0.438)^{a}$ | $0.525(0.483)^{a}$ | $0.498(0.485)^{a}$ | $0.513(0.486)^{a}$ |
| ENET $\alpha = 0.1$ | $0.886(0.251)^{a}$ | $0.817(0.345)^{a}$ | $0.750(0.398)^{a}$ | $0.777(0.392)^{a}$ |

### Supplementary Table S7: Post-hoc Tukey HSD by Cerebral Lobe

**Table S7:** Post-hoc Tukey HSD comparisons of *localization* and *blurring* accuracy between cerebral lobes on simulation-level means averaged across methods, for both electrode configurations. DIF: difference of means (first lobe minus second lobe). Only pairs reaching significance are shown; all unlisted pairs, including all lobe pairs for $V$ blurring accuracy, were non-significant ($p \geq 0.05$).

| Configuration | Comparison | DIF | $p$-value |
| --- | --- | --- | --- |
| *Localization accuracy* | | | |
| 10-10 | Frontal vs Occipital | $-0.113$ | $< 0.001$ |
| 10-10 | Frontal vs Parietal | $-0.082$ | $< 0.001$ |
| 10-10 | Occipital vs Temporal | 0.093 | $< 0.001$ |
| 10-10 | Parietal vs Temporal | 0.061 | 0.020 |
| 10-20 | Frontal vs Occipital | $-0.140$ | $< 0.001$ |
| 10-20 | Frontal vs Parietal | $-0.072$ | 0.009 |
| 10-20 | Occipital vs Parietal | 0.068 | 0.016 |
| 10-20 | Occipital vs Temporal | 0.139 | $< 0.001$ |
| 10-20 | Parietal vs Temporal | 0.071 | 0.010 |
| *Blurring accuracy* | | | |
| *No pairwise comparison reached significance after Tukey adjustment.* | | | |

### Supplementary Table S8: Post-hoc Tukey HSD by SNR Group

**Table S8:** Post-hoc Tukey HSD comparisons between SNR groups (Noise-free, Medium 5/10 dB, Low 10/15 dB) on simulation-level means averaged across methods and lobes, for both electrode configurations. DIF: difference of means (first group minus second group).

| Metric | Configuration | Comparison | DIF | $p$-value |
| --- | --- | --- | --- | --- |
| *Localization accuracy* | | | | |
| | 10-10 | Noise-free vs Medium | 0.139 | $< 0.001$ |
| | 10-10 | Noise-free vs Low | 0.101 | $< 0.001$ |
| | 10-10 | Medium vs Low | $-0.038$ | $0.076^{\dagger}$ |
| | 10-20 | Noise-free vs Medium | 0.166 | $< 0.001$ |
| | 10-20 | Noise-free vs Low | 0.096 | $< 0.001$ |
| | 10-20 | Medium vs Low | $-0.070$ | $< 0.001$ |
| *Blurring accuracy* | | | | |
| | 10-10 | Noise-free vs Medium | 0.118 | $< 0.001$ |
| | 10-10 | Noise-free vs Low | 0.088 | $< 0.001$ |
| | 10-10 | Medium vs Low | $-0.029$ | $0.360^{\dagger}$ |
| | 10-20 | Noise-free vs Medium | 0.217 | $< 0.001$ |
| | 10-20 | Noise-free vs Low | 0.141 | $< 0.001$ |
| | 10-20 | Medium vs Low | $-0.076$ | 0.013 |

$^{\dagger}$ non-significant ($p \geq 0.05$).

### Supplementary Table S9: Cluster-Robust Sensitivity Analysis

**Table S9:** Sensitivity analysis of the primary linear mixed-effects results using ordinary least squares with cluster-robust standard errors grouped by simulation (600 clusters, 4,800 observations per metric). Wald $\chi^2$ statistics for method, configuration, and their interaction are shown for each metric; all effects remained significant after clustering.

| Metric | Effect | $\chi^2_{\text{cluster}}$ | $p$-value |
| --- | --- | --- | --- |
| $J$ Localization | Method | 701.18 | $< 0.001$ |
| | Configuration | 11.54 | $< 0.001$ |
| | Method × Configuration | 80.40 | $< 0.001$ |
| $J$ Blurring | Method | 1260.78 | $< 0.001$ |
| | Configuration | 38.30 | $< 0.001$ |
| | Method × Configuration | 253.43 | $< 0.001$ |
| $V$ Localization | Method | 895.70 | $< 0.001$ |
| | Configuration | 12.94 | $< 0.001$ |
| | Method × Configuration | 71.94 | $< 0.001$ |
| $V$ Blurring | Method | 635.79 | $< 0.001$ |
| | Configuration | 13.86 | $< 0.001$ |
| | Method × Configuration | 125.64 | $< 0.001$ |

Residual diagnostics for the primary models indicated non-normality (Shapiro–Wilk $p < 0.001$) and heteroscedasticity across methods (Levene $p < 0.001$) for all four metrics, motivating this sensitivity analysis.

### Supplementary Table S10: Method-Specific SNR Effects

**Table S10:** Kruskal–Wallis tests comparing the three SNR groups within each method and configuration for all four accuracy metrics. $H$ statistics and Holm-adjusted $p$-values (corrected across the eight methods within each metric and configuration) are reported. $^\dagger$ denotes non-significant effects ($p \geq 0.05$).

| Method | 10-10 | | 10-20 | |
|---|---|---|---|---|
| | $H$ | $p_{\text{Holm}}$ | $H$ | $p_{\text{Holm}}$ |
| *J Localization* | | | | |
| MN | 34.01 | $< 0.001$ | 13.69 | 0.003 |
| wMN | 5.16 | $0.152^\dagger$ | 6.02 | $0.087^\dagger$ |
| LORETA | 20.33 | $< 0.001$ | 6.26 | $0.087^\dagger$ |
| eLORETA | 149.56 | $< 0.001$ | 46.04 | $< 0.001$ |
| Lasso | 19.79 | $< 0.001$ | 35.69 | $< 0.001$ |
| ENET $\alpha = 0.5$ | 6.80 | $0.100^\dagger$ | 43.62 | $< 0.001$ |
| ENET $\alpha = 0.9$ | 18.67 | $< 0.001$ | 43.44 | $< 0.001$ |
| ENET $\alpha = 0.1$ | 0.80 | $0.670^\dagger$ | 28.34 | $< 0.001$ |
| *J Blurring* | | | | |
| MN | 74.46 | $< 0.001$ | 28.58 | $< 0.001$ |
| wMN | 52.51 | $< 0.001$ | 21.82 | $< 0.001$ |
| LORETA | 0.71 | $1.000^\dagger$ | 1.32 | $0.518^\dagger$ |
| eLORETA | 100.99 | $< 0.001$ | 30.88 | $< 0.001$ |
| Lasso | 50.42 | $< 0.001$ | 74.87 | $< 0.001$ |
| ENET $\alpha = 0.5$ | 0.62 | $1.000^\dagger$ | 62.38 | $< 0.001$ |
| ENET $\alpha = 0.9$ | 11.38 | 0.010 | 71.29 | $< 0.001$ |
| ENET $\alpha = 0.1$ | 23.67 | $< 0.001$ | 48.26 | $< 0.001$ |
| *V Localization* | | | | |
| MN | 25.75 | $< 0.001$ | 9.40 | 0.027 |
| wMN | 11.42 | 0.010 | 6.76 | $0.068^\dagger$ |
| LORETA | 22.58 | $< 0.001$ | 4.30 | $0.117^\dagger$ |
| eLORETA | 138.59 | $< 0.001$ | 60.42 | $< 0.001$ |
| Lasso | 16.39 | 0.001 | 42.70 | $< 0.001$ |
| ENET $\alpha = 0.5$ | 5.44 | $0.077^\dagger$ | 39.54 | $< 0.001$ |
| ENET $\alpha = 0.9$ | 13.33 | 0.005 | 41.39 | $< 0.001$ |
| ENET $\alpha = 0.1$ | 6.52 | $0.077^\dagger$ | 20.85 | $< 0.001$ |
| *V Blurring* | | | | |
| MN | 113.35 | $< 0.001$ | 17.63 | $< 0.001$ |
| wMN | 75.15 | $< 0.001$ | 13.98 | 0.002 |
| LORETA | 7.53 | 0.046 | 1.72 | $0.424^\dagger$ |
| eLORETA | 48.69 | $< 0.001$ | 61.37 | $< 0.001$ |
| Lasso | 80.34 | $< 0.001$ | 55.96 | $< 0.001$ |
| ENET $\alpha = 0.5$ | 18.14 | $< 0.001$ | 43.39 | $< 0.001$ |
| ENET $\alpha = 0.9$ | 49.99 | $< 0.001$ | 46.31 | $< 0.001$ |
| ENET $\alpha = 0.1$ | 7.38 | 0.046 | 26.70 | $< 0.001$ |
